# An insular stress ensemble and its basolateral amygdala afferents in stress encoding

**DOI:** 10.64898/2026.12.23.775284

**Authors:** Aditi B. Buch, Tatiyana L. Adkins, Jincy R. Little, Benjamin M. Williams, Ava L. Shipman, Clayton C. McIntyre, Paul J. Laurienti, Samuel W. Centanni

**Affiliations:** Department of Translational Neuroscience, Wake Forest University School of Medicine, Winston-Salem, NC, United States; Department of Radiology, Wake Forest University School of Medicine, Winston-Salem, NC, United States

**Author notes:** Corresponding author: Samuel W Centanni, PhD Medical Center Blvd, Winston-Salem, NC 27157-1083.

**Keywords:** restraint stress, amygdala, insular cortex, whole-brain imaging, negative affect

## Abstract

Stress drives vulnerability to neuropsychiatric disorders, yet the acute neuroadaptations that define the stress response and how they are shaped by prior experience remain poorly understood. Uncovering prodromal indicators of maladaptive stress responses is essential for earlier disease intervention. Here, we isolate a stable stress-activated neuronal ensemble in the mouse mid-insular cortex. Chemogenetic inhibition of this ensemble alters subsequent negative affect-like behavior in a modality-specific manner. Unexpectedly, this predominantly non-GABAergic stress ensemble does not overlap with the stress-sensitive insula-BNST projection neurons through which the mid-insula is known to drive negative emotional states. Instead, the ensemble synapses directly onto those projection neurons through an excitatory microcircuit under strong feedforward inhibition, positioning a local microcircuit as a gate on mid-insula output to the BNST. Whole-brain mapping uncovered the anterior basolateral amygdala (aBLA) as a primary afferent to this ensemble. With repeated stress, aBLA-insula neurons exhibit a temporal shift closer to the onset of an active coping bout, while the response magnitude, the broader aBLA population, and coping behavior remain unchanged. This circuit-level temporal refinement is accompanied by higher global efficiency across salience network regions after repeated stress. Together, these findings define an insular stress ensemble that governs BNST output through locally gated microcircuitry. A population of aBLA neurons projecting to an insular stress ensemble is selectively recruited and sharpened with repeated exposure, revealing a circuit mechanism through which response timing, and not magnitude, encodes stress history.

## INTRODUCTION

Stress is central to allostasis, the process through which the brain sustains physiological stability by anticipating the body’s needs rather than reacting to them. Acute stress is adaptive, recruiting anticipatory physiological and behavioral responses to meet impending demand (*1*). However, chronic stress can degrade this regulation and contribute to dysfunction across multiple physiological systems (*2*, *3*), exacerbating a wide range of diseases, including a particularly strong influence on affective disorders (*4*, *5*). While a wealth of research has characterized the lasting alterations stress produces in the brain and behavior, far less is known about neuronal signaling during a stressor, and even less about the active responses it evokes. Understanding the neural adaptations that encode the stress response and its influence on emotional state is essential for identifying vulnerability to psychiatric disorders.

The insular cortex (insula) plays a crucial role in the brain’s salience network, regulating the switch from the default mode network to the executive control network (*6*, *7*) and conveying interoceptive cues through cortical and subcortical connections. As a core node of this network, the insula determines how, when, and to what degree salient positive and negative stimuli are encoded. Abnormalities in insular function are a critical driver of negative emotional symptoms in mood disorders (*8*). Acute stress heightens insula activity and functional connectivity (*9*, *10*). The middle insula subregion is instrumental for integrating sensory, interoceptive, and emotional information to guide behavioral action (*11*). Stress integration within the mid-insula is critical for maintaining negative emotional states and occurs through distinct cortical and subcortical circuits (*12–14*). Taken together, the mid-insula is an important node of the stress network, and a key substrate for stress-related behaviors.

The functional heterogeneity of the insula can confound cumulative mid-insula output by masking the nuanced roles insular circuits and ensembles play in guiding and encoding behavior. Distinct insula neurons exhibit different *in vivo* firing patterns that encode taste, cue-induced cocaine seeking (*15*), and social exploration (*16*). Genetically tagging stimulus-evoked insula neurons has uncovered inflammation ensembles (*17*) and distinct fear and extinction ensembles with unique subcortical regulators (*18*). Stress-evoked ensembles remain undefined in the insula, though studies in other regions provide precedent.

Activation of a bed nucleus of the stria terminalis (BNST) stress ensemble increased anxiety-like behavior and reduced sleep, whereas inhibition alleviated these deficits (*19*). In the nucleus accumbens (ACB), inhibiting an early-life stress-activated ensemble worsened social avoidance (*20*), while inhibiting a comparable ensemble in the basolateral amygdala (BLA) prevented the onset of depression-like phenotypes in adulthood (*21*). Collectively, these studies establish ensemble-based approaches as a powerful route to delineating behavioral state encoding, yet the role of ensembles in the insula remains poorly defined, as does how repeated stress reshapes the broader salience network to alter the representation of subsequent stressors.

Here, we elucidate a stress-activated neuronal ensemble in the mid-insula and characterize its functional and structural roles within mid-insular microcircuits in a mouse model. We manipulated this stress ensemble to alter adaptive responding during specific negative affect-evoking behaviors. Further, the stress ensemble functionally influences a distinct mid-insula population of cells that project to the BNST. Whole-brain circuit mapping revealed upstream regulatory afferents of this mid-insular stress ensemble, including a particularly robust projection from the anterior basolateral amygdala (aBLA). Acute and repeated stress recruit the aBLA-mid-insula circuit. While the activity in this circuit remains stable across exposures, the response of aBLA-mid-insula neurons shifts earlier with repeated stress, an effect that is absent when measuring bulk aBLA activity. We extended this work by investigating how stress reorganizes salience-related brain regions from a network perspective. Taken together, this work advances our understanding of the broader stress network and points to stress-specific ensembles and circuits as targets for combating stress-related disorders.

## MATERIALS AND METHODS

### See Supplemental for detailed methods

Male and Female C57BL/6J mice, FosTRAP^2A-iCreERT2^, and FosTRAP^2A-iCreERT2^ x Ai9(RCL-tdT) mice were purchased from The Jackson Laboratory. All genetic crosses are on a C57BL/6J background and were bred in-house. Mice were group housed with *ad libitum* food and water access on a 12h light/dark cycle. All experimental procedures were conducted with the approval of the Institutional Animal Care and Use Committee at Wake Forest University.

Restraint stress was conducted as previously described (*12*, *14*). In brief, following a one-hour acclimation period and, when applicable, 60 minutes after drug administration, mice were placed into the restraining device, RESTRAINT (*14*), for one hour. For repeated restraint stress, mice underwent four consecutive additional days after the “acute stress” day. Videos were recorded as previously described (*22*). DeepLabCut (*23*) was used for pose estimation. A R script (*12*, *14*) was used to determine the independent bouts of body movement while in the tube. A whole-body struggle bout was quantified as simultaneous head and tail movement. All other behaviors (NSFT, Startle, Light/Dark, Marble Burying) were performed as previously described (*24–26*).

Whole brain imaging was performed using the SHIELD delipidation protocol (*27*). Brains were imaged on a SmartSPIM light sheet microscope (LifeCanvas Tech) and analyzed using SmartAnalytics (LifeCanvas Tech) (*13*).

All analyses were performed using DeepLabCut, RStudio, MATLAB, and GraphPad Prism. Four videos from bulk aBLA recordings failed to meet the tracking quality threshold and were instead manually scored and independently validated by a blinded experimenter. GCaMP signals were time-locked to behavior using MATLAB scripts (*12*, *14*), and photometry data are presented as mean z-scores across mice. Positive correlations of regional fosTRAP (acute) or c-Fos (repeated) expression were retained as weighted network edges; all network analyses were conducted using the Brain Connectivity Toolbox (*28*). Sample sizes were based on prior studies and designed to detect biologically meaningful effects while adhering to ethical guidelines. Outliers determined by the ROUT outlier test were excluded (n=1 from struggle bout duration). All data presented as mean± SEM, with significance value set at p < 0.05. Specific statistical tests are detailed in figure legends.

## RESULTS

### A stress-activated neuronal ensemble in the mid-insula is recruited during subsequent negative affect-evoking behavioral assays

To identify and isolate a stimulus-specific neuronal ensemble, we used a FosTRAP2A knock-in mouse (*29*), which uses the endogenous *c-fos* promoter to drive Cre recombinase activity in active neurons. The tagging window is opened for 4-6h with administration of 4-hydroxytamoxifen (4-OHT), allowing for the isolation of behaviorally linked ensembles. The restraint stress model was chosen for isolating a mid-insula stress ensemble because it 1) reliably increases plasma corticosterone levels, indicating increased activity within the hypothalamic-pituitary-adrenal (HPA) axis and *c-fos* expression across various brain regions, including the cortex and hypothalamus (*30*), 2) minimizes external environmental stimuli and sensory inputs that could induce insula *c-fos* in neurons outside of the stress ensemble, and 3) induces active coping in the form of escape behavior or struggle bouts (*12*, *14*, *31*) that are pharmacologically linked to negative affect behaviors (*32*). FosTRAP2A mice were injected with a Cre-dependent fluorescent reporter virus (AAV5.FLEx.tdTomato) into the mid-insula. 4-OHT (30 mg/kg i.p.) was administered 60 minutes before a 1-hour restraint stress exposure (Figure 1A). Restraint stress produced a higher density of mid-insula FosTRAPed cells relative to controls (Figure 1B, C). We next investigated the stability of the mid-insula stress ensemble and whether it can be modulated to mitigate negative affect-like behaviors beyond restraint stress. A Cre-dependent DREADD, AAV5.hSyn.DIO.hM4Di.mCherry (hM4Di), was injected in the mid-insula of FosTRAP2A mice. The stress ensemble was TRAPed during acute restraint stress, enabling hM4Di expression exclusively in the stress ensemble. Mice then underwent a series of behavioral tests. The DREADD agonist Deschloroclozapine (DCZ, 0.5mg/kg, i.p.) or vehicle was given thirty minutes before each test (Figure 1D-E). First, mice underwent a test that relies on hyponeophagia (*33*) to probe for a negative affect-like phenotype, the Novelty Suppressed Feeding Test (NSFT), during which inhibition of the stress ensemble decreased latency to eat (Figure 1F). Next, mice underwent marble burying, which tests repetitive, anxiety-like behavior. No effects of ensemble hM4Di were noted in total numbers of marbles buried after 30 minutes (Figure 1G). On a test for avoidance behavior, the Light/Dark Box, time spent in the light chamber was similar between groups (Figure 1H). In addition to anxiety-like phenotypes, stress increases startle responses to an unexpected stimulus in rodents (*24*, *34*). Mice were exposed to a tactile (airpuff), auditory (acoustic), and somatosensory (footshock) stimulus, with startle response measured. Mid-insular stress ensemble hM4Di activation did not affect airpuff startle (Figure 1I). In contrast, acoustic startle was higher when the stress ensemble was inhibited (Figure 1J). During footshock startle, inhibiting the mid-insular stress ensemble produced lower startle responses (Figure 1K). Chemogenetic stress ensemble inhibition did not affect other commonly quantified measures of negative affect on these tests (Figure S1).

**Figure 1:**
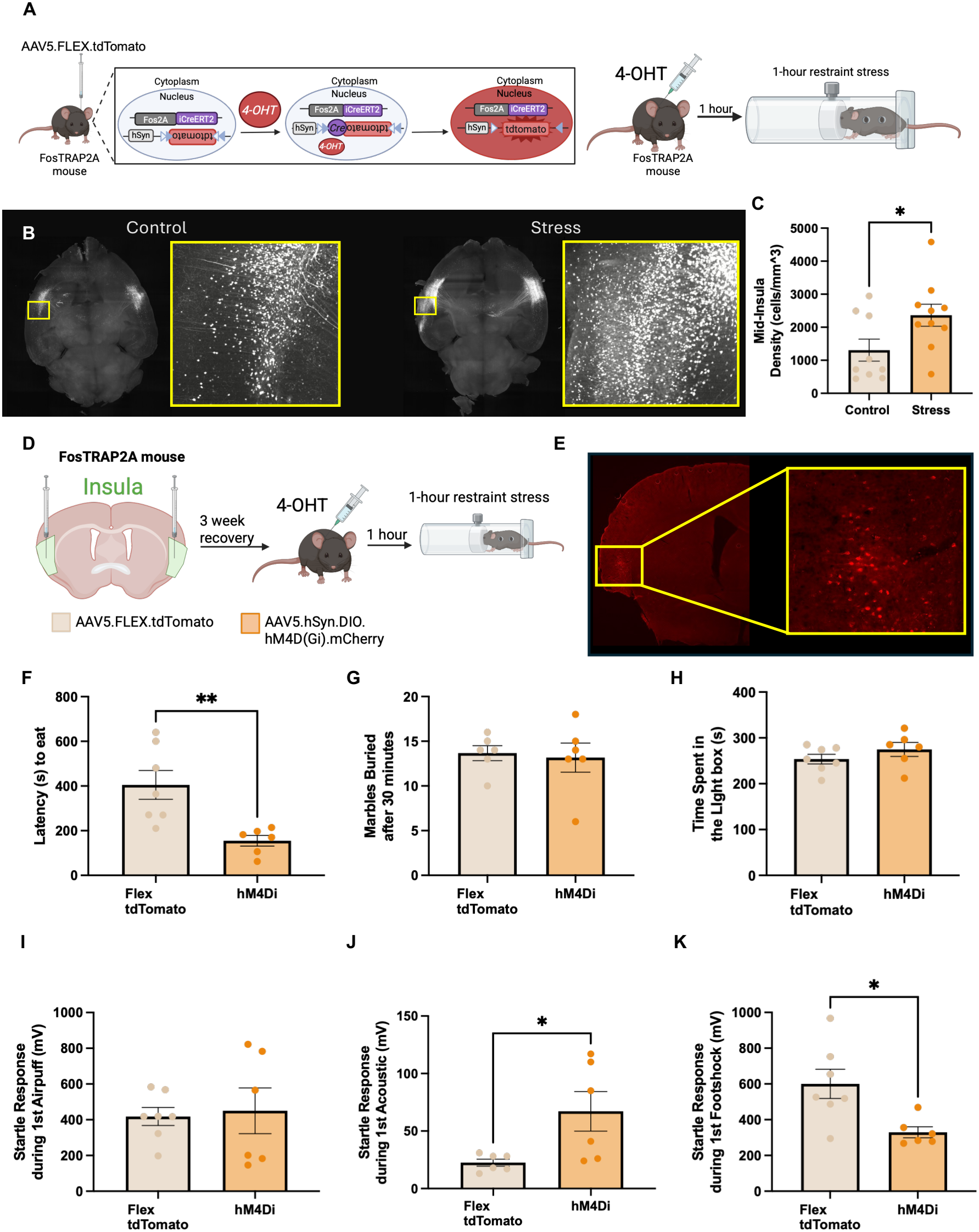
A mid-insula stress ensemble impacts subsequent negative affect-like behaviors. **A** Mid-insula of FosTRAP mice were injected with Cre-recombinase and TRAPed during one hour of acute restraint stress. **B** Representative whole-brain images from a control and stress animal. **C** Mice that underwent stress during the TRAPing window had a higher density of *cfos*+ cells in the mid-insula compared to controls (Student’s t-test: t_(17)_=2.239, p=0.0388). **D** Experimental timeline: FosTRAP mice (n= 13, m: 7, f: 6) were bilaterally injected with a Cre-dependent inhibitory DREADD (hM4Di) and TRAPed during restraint stress. hM4Di was activated with the DREADD agonist DCZ prior to each behavioral assay. **E** Representative image of hM4Di expression in the mid-insula. **F** Chemogenetic inhibition of the mid-insular stress ensemble during the Novelty Suppressed Feeding test decreased the latency to first bite (Student’s t-test: t_(11)_=3.399, p=0.0059). **G** Mid-insula stress ensemble hM4Di activation prior to marble burying did not alter anxiety-like behavior (Student’s t-test: t_(11)_=0.5064, p=0.6226). **H** Insula stress ensemble hM4Di did not impact time spent on the light-dark box (Student’s t-test: t_(11)_=1.165, p=0.2687). **I** stress ensemble hM4Di did not alter Airpuff startle response (Student’s t-test: t_(11)_=0.2461, p=0.8102). **J** During acoustic startle, mid-insula stress ensemble hM4Di caused a higher startle response (Student’s t-test: t_(10)_=2.557, p=0.0285). **K** During .4mA footshock startle, mid-insula stress ensemble hM4Di resulted in a lower startle response (Student’s t-test: t_(11)_=2.910, p=0.0142). Data represented as mean± SEM. *p < 0.05, **p < 0.01.

### Mid-insular stress ensemble is a distinct non-GABAergic population that functionally modulates the circuit dynamics of BNST projecting mid-insula neurons

The bed nucleus of the stria terminalis (BNST) is a stress-sensitive component of the extended amygdala that receives dense inputs from the mid-insula and mediates behavioral responses during and after stress (*12*, *14*). We hypothesized that the mid-insula stress ensemble consists of neurons that project to the BNST. To determine whether the insula stress ensemble overlaps with BNST-projecting mid-insula neurons, retrograde eGFP (AAVrg.eGFP) was injected into the dorsal BNST (dBNST) and a Cre-dependent tdTomato (AAV5.FLEx.tdTomato) into the mid-insula of FosTRAP2A mice (Figure 2A). The insula stress ensemble was TRAPed during one hour of restraint stress, using the approach detailed above. The mid-insula-BNST cells are largely distinct from the stress ensemble population, although the two groups were frequently located in proximity to one another (Figure 2B).

**Figure 2:**
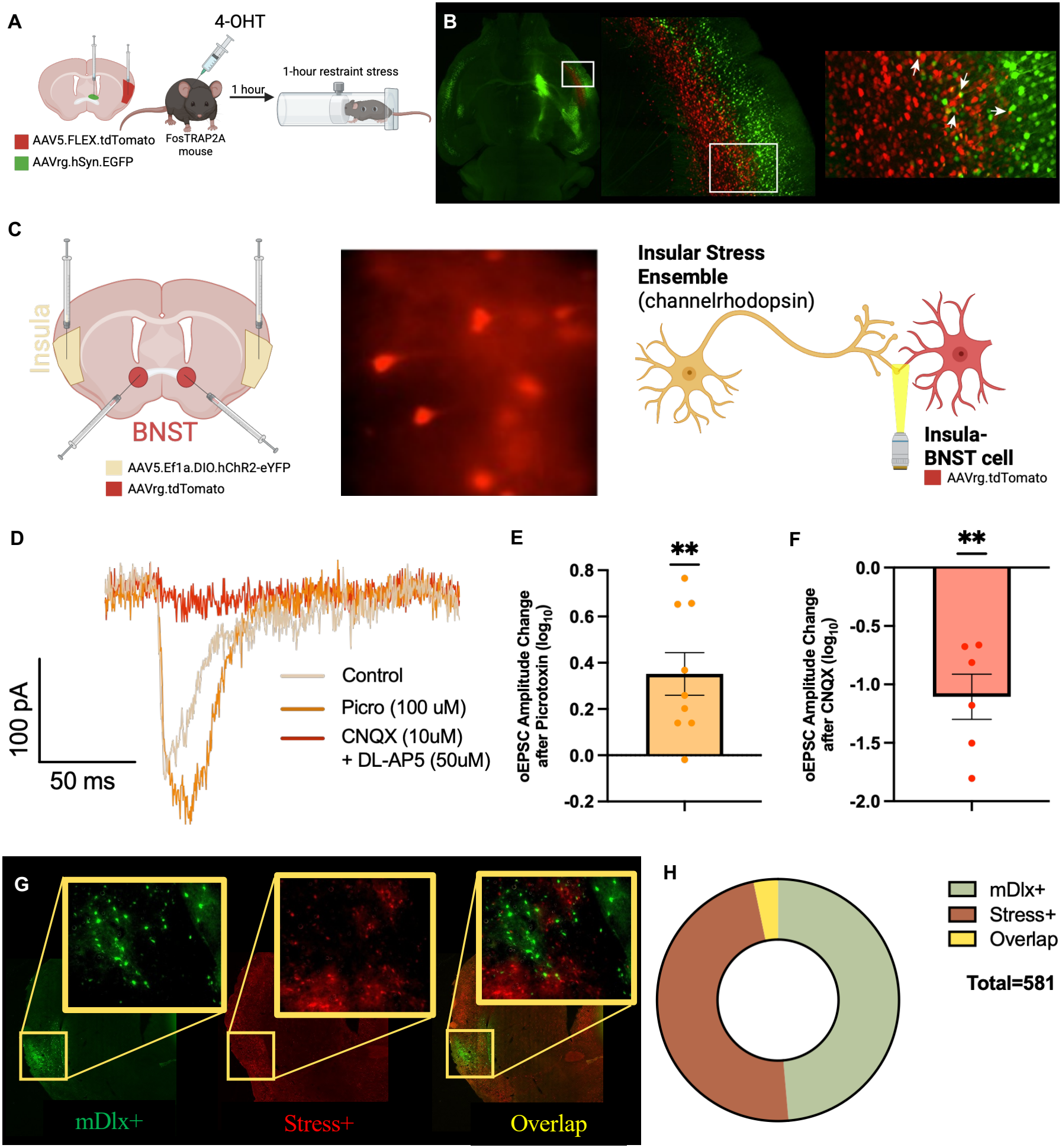
Characterizing the mid-insular stress ensemble and its functional relationship with the insula-BNST circuit. **A** Experimental scheme. Cre Recombinase was injected into the right mid-insula of FosTRAP mice to label stress-TRAPed cells. A retrograde eGFP was injected into the right dBNST to visualize BNST-projecting mid-insula cells. 4-OHT was injected before acute restraint stress to capture the mid-insula stress ensemble. **B** Representative insula image with two distinct populations of cells within the mid-insula with minimal overlap but spatial proximity in layers 2/3 (white arrows). The red cells represent the TRAPed cells active during acute restraint stress, while the green cells represent the BNST projecting cells. **C** Viral strategy for channelrhodopsin-2(ChR2)-assisted circuit mapping (CRACM) (n=6) and confirmation of tdTomato+ BNST projecting neurons in the mid-insula. **D** Representative traces showing responses to optical stimulation under baseline conditions and following bath applications of picrotoxin and CNQX+DL-AP5. **E** Bath application of picrotoxin resulted in a marked increase in the EPSC responses of the mid-insula-BNST cells following the optical stimulation of the mid-insular stress ensemble (mean log_10_ change = 0.35 ± 0.09, ∼1.7-fold increase; one-sample t- and Wilcoxon test against hypothetical mean=0, t(_8_)_=_3.81, p = 0.005). **F** Bath application of CNQX and DL-AP5 blocked the EPSC signal of the mid-insula-BNST cells following optical stimulation of the mid-insular stress ensemble (mean log_10_ change = -1.10 ± 0.19, ∼4-fold decrease; one-sample t- and Wilcoxon test against hypothetical mean=0, t(_5_)_=_5.73, p=0.002). **G** Representative mid-insular image and quantification of cells (n=7, m:6, f:2) within the stress ensemble that expressed the mDlx enhancer. **H** Quantification of average cell counts per animal expressing mDlx alone, tdTomato alone (stress), or both. Data represented as mean± SEM. **p < 0.01.

To explore a potential synaptic connection between the stress ensemble and mid-insula-BNST cells, we used channelrhodopsin-2(ChR2)-assisted circuit mapping (CRACM) (*35*). Cre-dependent ChR2 (AAV5.Ef1a.DIO.hChR2-eYFP) was infused into the mid-insula of FosTRAP2A mice to express ChR2 in the stress ensemble, and AAVrg.tdTomato in the dBNST to identify mid-insula-BNST cells (Figure 2C). Photostimulation of ChR2-expressing stress-ensemble neurons produced an optically-evoked postsynaptic excitatory current (oEPSC) in 12/14 recorded mid-insula-BNST cells across 6 mice (Figure 2D-F). To test whether GABA_A_R signaling influences this functional connection, picrotoxin (100 uM), a GABA_A_R antagonist, was bath-applied to 9/12 responsive slices. oEPSC amplitude increased in response to picrotoxin (Figure 2E). To investigate the glutamatergic influence of mid-insular stress ensemble on the mid-insula-BNST cells, CNQX (GluA antagonist,10 μM) and DL-AP5 (GluN antagonist, 50 μM) were bath-applied after picrotoxin in 6/9 slices. This ablated the oEPSC current (Figure 2F), suggesting a direct glutamatergic connection between stress ensembles and BNST-projecting mid-insula neurons, with an indirect GABAergic influence likely originating from local interneurons. Next, to determine whether the stress ensemble is primarily excitatory or inhibitory, we injected an mDlx-tag (AAV5-mDlx-GFP) into the mid-insula of FosTRAP mice, broadly labeling GABAergic interneurons (*36*). Mice were TRAPed during acute restraint stress. The mDlx-expressing cells and the mid-insular stress ensemble were largely distinct (Figure 2G,H), reinforcing the notion that the stress ensemble is a predominantly non-GABAergic population that exerts direct functional control over insula-BNST neurons.

### Whole-brain circuit mapping of the mid-insula during stress reveals upstream stress ensemble regulators

Given minimal overlap of insula-BNST neurons and the stress ensemble, we sought to build the larger stress ensemble network by mapping ensemble afferents throughout the brain. A retrograde Cre-dependent virus (AAVrg.FLEx.tdTomato) was injected into the mid-insula of FosTRAP2A mice and trapped during restraint stress (Figure 3A). Whole-brain light-sheet imaging followed by automated cell detection mapped onto the Allen Brain Atlas revealed various mid-insular stress ensemble afferents, including several sensory processing areas such as somatomotor and olfactory regions (Figure 3B). Among these, the anterior basolateral amygdala (aBLA) was particularly intriguing given the BLA’s role in regulating emotions and stress-related behaviors (*37*, *38*). The BLA and insula are highly interconnected and have been implicated in maintaining reward memory, taste encoding, and shaping social preference (*39–41*).

**Figure 3:**
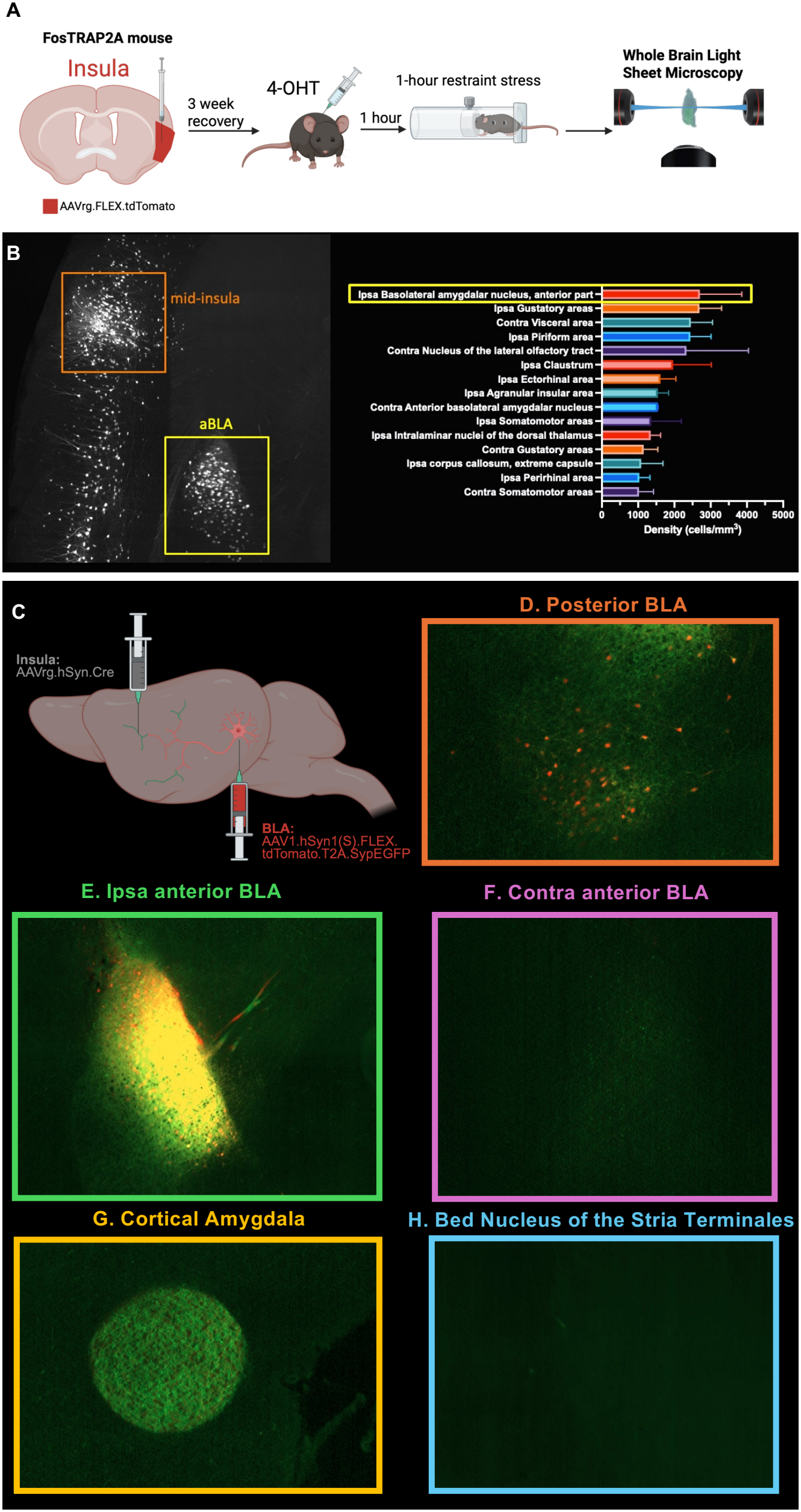
Whole-brain circuit mapping of mid-insula afferents and aBLA-insula collaterals. **A** Experimental Timeline. FosTRAP mice (n=3) were microinjected in the mid-insula with a retrograde tracer and TRAPed during one hour of restraint stress. Whole-brain imaging was performed. **B** Quantification of the top 15 regions with dense afferent projections to the mid-insular stress ensemble. **C** Viral strategy to tag collateral projections of the aBLA-mid-insula neurons in WT mice (n=4, f= 4). Red represents starter cells and passing fibers, while green represents terminals with synaptophysin expression. Zoomed images of areas with collateral projections of aBLA-mid-insula neurons. Terminals were identified in **D** posterior BLA, **E** ipsilateral BLA, **F** contralateral BLA, and **G** cortical amygdala. **H** No terminal expression was observed in the BNST.

To explore the broader influence of this aBLA-mid-insula circuit and its effects on amygdalar and extended amygdalar circuitry, we used viral tracing to map mid-insula-projecting aBLA collateral fibers within the amygdala. A retrograde Cre recombinase (AAVrg.Cre) was injected into the mid-insula and a Cre-dependent synaptophysin virus (AAV1.hSyn1(S).FLEX.tdTomato.T2A.SypEFGP) into the aBLA in mice (Figure 3C). Light sheet imaging revealed fluorescent starter cells (aBLA-mid-insula) and passing fibers (tdTomato), while terminals were tagged with GFP fused to synaptophysin. Analysis in the amygdala and extended amygdala revealed terminals in several areas, including ipsilateral aBLA (interneurons), contralateral aBLA, posterior BLA, and cortical amygdalar area (Figure 3D-G). Collateral terminals were not detected in the BNST (Figure 3H). Collectively, aBLA neurons projecting to the mid-insula display extensive intra-amygdalar collateralization with multiple regions of the amygdala involved in emotional memory encoding and valence processing, highlighting the potential role of the aBLA-mid-insula as an integrator of stress processing.

### Anterior basolateral amygdala (aBLA) dynamics under acute and repeated restraint stress

Although the BLA is highly implicated in acute and repeated restraint stress (*42*, *43*), the *in vivo* population dynamics encoded across repeated stress exposures is unknown. To understand how the aBLA is recruited during stress, we recorded GCaMP activity in the aBLA (Figure 4A, G) during acute restraint stress. aBLA activity was time-locked to the onset of the struggle bout, a proxy for a heightened stress state (*14*, *31*, *32*). During restraint, the maximum amplitude of average aBLA GCaMP activity increased after the onset of a struggle bout (Figure 4B-D). Repeated restraint stress leads to habituation of the HPA axis, via reduced corticosterone levels (*30*). Given the BLA’s role in encoding emotional salience (*44*, *45*), we investigated whether aBLA GCaMP activity patterns adapted to repeated restraint stress. The average maximum magnitude of aBLA GCaMP activity during repeated restraint was comparable to that of acute exposure (Figure 4E). Further, the time to maximal activity relative to struggle bout onset remained consistent across both exposures (Figure 4F), indicating that the bulk aBLA shows consistent stress response across repeated exposures.

**Figure 4:**
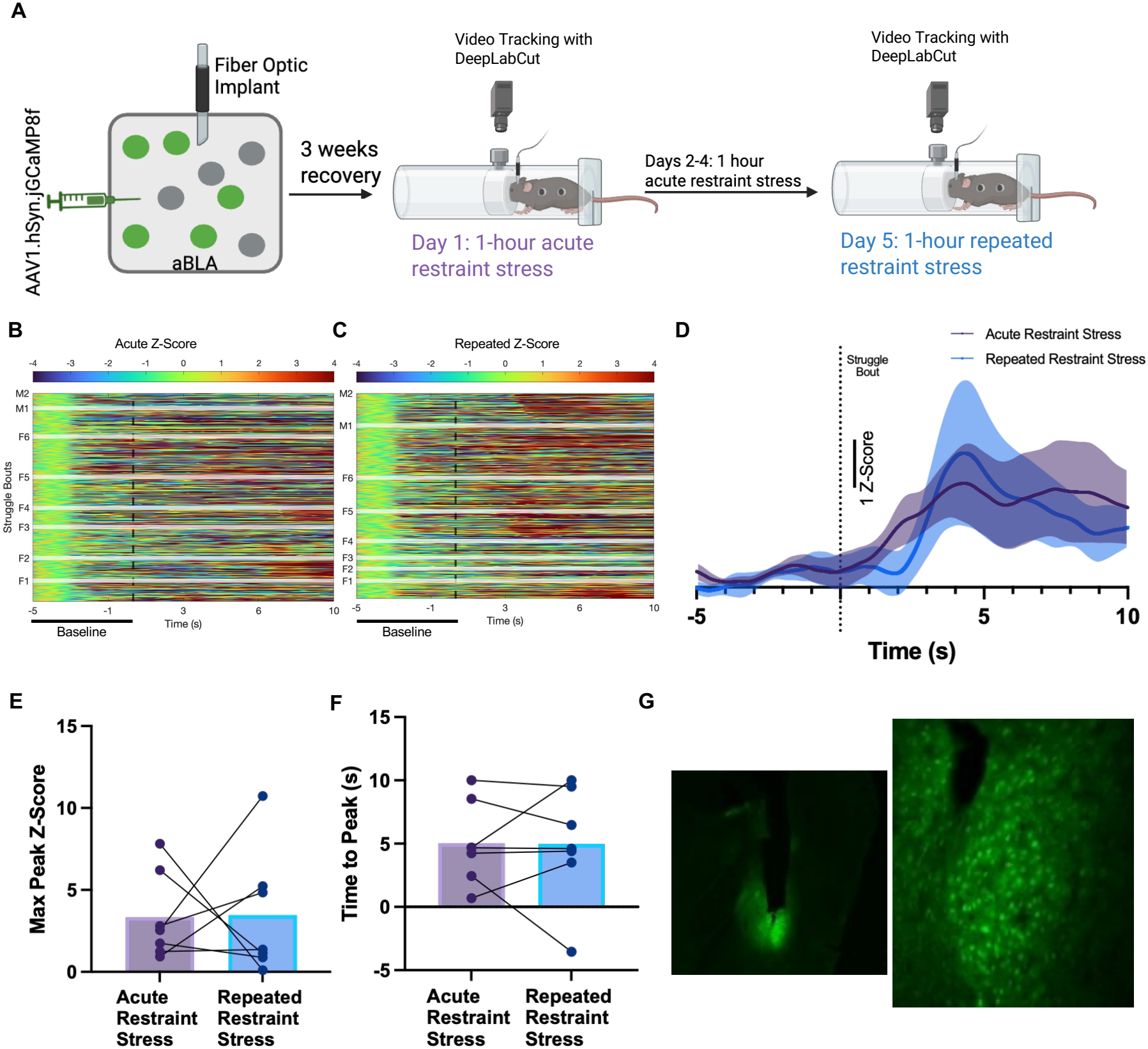
*In vivo* profiling of anterior basolateral amygdala dynamics under acute and repeated restraint stress. **A** Experimental scheme. Mice (n=8, m: 2; f: 6) were microinjected with the fluorescent calcium indicator GCaMP and a fiberoptic implant in the anterior basolateral amygdala (aBLA). Mice underwent five days of one-hour restraint stress. *In vivo* fiber photometry to record GCaMP activity was conducted during restraint stress on day one (acute) and five (repeated). Heatmaps for GCaMP responses aligned to each struggle bout during **B** Acute and **C** Repeated restraint stress. Each row represents struggle bouts, grouped by animal. **D** Average GCaMP activity in the aBLA at the onset of a struggle bout increased during acute and repeated stress (2-way ANOVA, onset: F(_1,6_)_=_16.4, p=0.0067). **E** The maximum amplitude of GCaMP activity in the aBLA during acute and repeated restraint stress (Paired t-test: t(_6_)=0.067, p=0.9482). **F** Both stress exposures resulted in comparable time to reach maximum GCaMP activity (Paired t-test: t(_6_)=0.0353, p=0.9730). **G** Representative histological image of fiber optic implant and GCaMP expressed in the aBLA. Data represented as mean± SEM.

### Structural and functional characterization of the BLA-mid-insula circuit during acute and repeated restraint stress

Because bulk aBLA activity patterns were unchanged across stress exposures, we next characterized the mid-insula projecting aBLA population specifically. To measure the overlap between stress-activated and mid-insula-projecting aBLA neurons, we injected retrograde eGFP (AAVrg.hSyn.eGFP) into the mid-insula of FosTRAPxAi9 mice before restraint TRAPing (Figure 5A). Of aBLA stress ensemble neurons, 27.1% (129/426) projected to the mid-insula, and 21.5% (129/601) of mid-insula projecting aBLA neurons were recruited during stress (Figure 5B). To investigate whether this circuit is active *during* a stressor, we injected GCaMP into the aBLA (AAV9.hSyn.GCaMP8s), placed a fiberoptic in the mid-insula, and recorded aBLA terminal activity in the mid-insula during a mild (0.4mA) unexpected footshock. Terminal GCaMP increased at the onset of a footshock, confirming that the circuit is functionally active (Figure S2).

**Figure 5:**
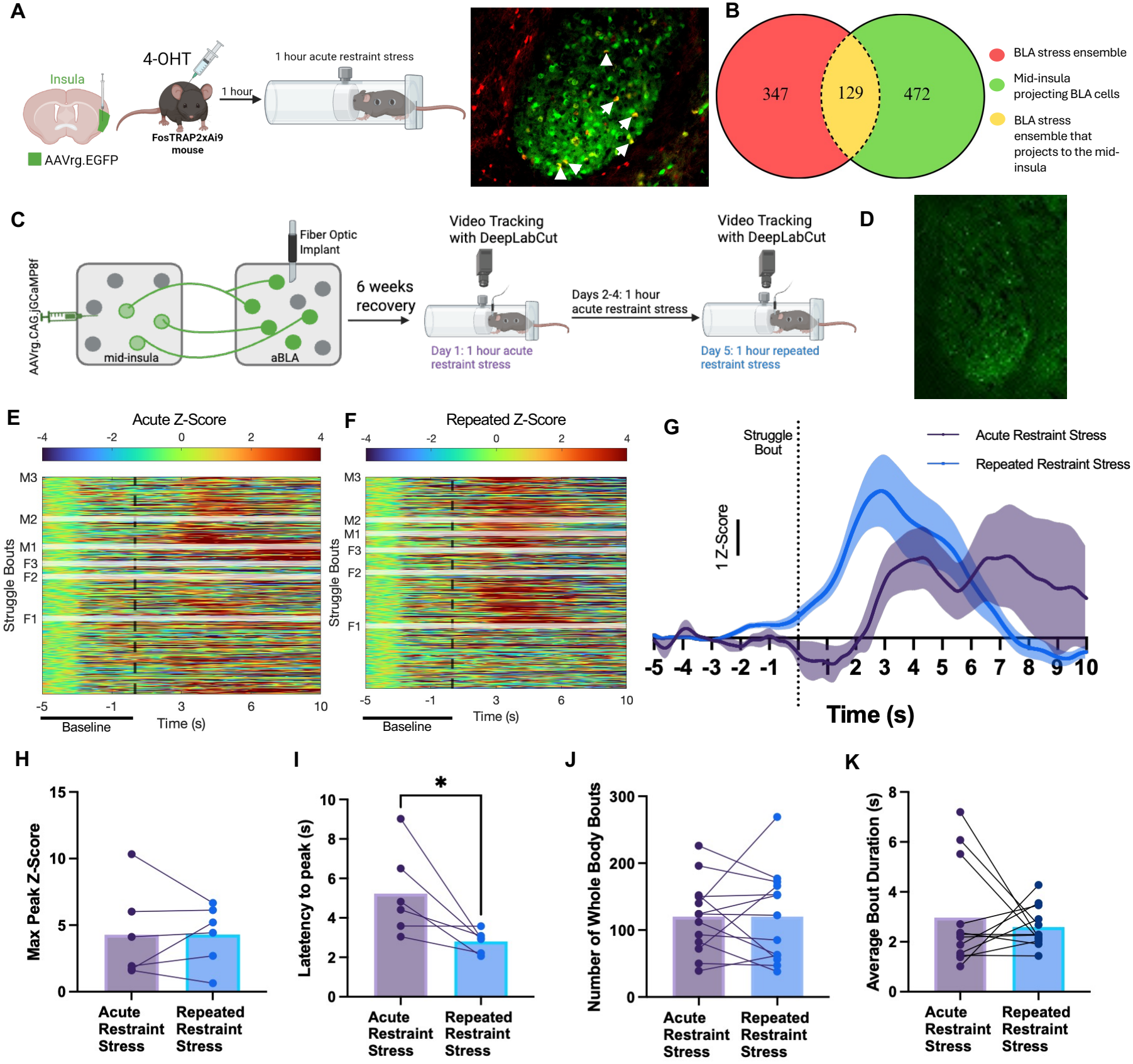
Characterization of the aBLA-mid-insula circuit during acute and repeated restraint stress. **A** Experimental scheme and a representative image. FosTRAPxAi9 mice (n= 5, m:3, f: 2) were bilaterally microinjected with a retrograde tracer in their mid-insula. Mice were TRAPed during a one-hour restraint stress session. aBLA slices were collected and imaged to identify mid-insula projecting BLA cells that were active during stress. **B** Quantification of the average number of cells found within the aBLA that project to the mid-insula and are active during restraint stress. **C** Experimental scheme. WT mice (n=6, m:3; f:3) were microinjected with a retrograde GCaMP in the mid-insula, and a fiberoptic implant was placed in the anterior basolateral amygdala (aBLA). Mice underwent five days of one-hour restraint stress. *In vivo* fiber photometry was conducted during restraint stress on day one (acute) and five (repeated). **D** Representative histological image of rgGCaMP expression in the aBLA. **E** Heat map for time-locked GCaMP activity around a struggle bout during acute stress. **F** Heat map for time-locked GCaMP activity around a struggle bout during repeated stress. Each row represents struggle bouts, grouped by animal. **G** Average GCaMP activity in the aBLA-mid-insula circuit at the onset of a struggle bout increased during acute and repeated stress (2-way ANOVA: onset: F(_1, 5_)=13.52, p=0.0143). **H** The maximum amplitude of GCaMP activity in the aBLA-mid-insula circuit during acute and repeated restraint (Paired t-test: t(_5_)=0.016, p=0.9912). **I** Time to reach the maximum amplitude of GCaMP activity in the aBLA-mid-insula circuit during acute and repeated restraint stress (Paired t-test: t(_5_)=2.704, p=0.0426). Across both *in vivo* experiments, **J** The total number of struggle bouts during acute and repeated restraint stress (Paired t-test: t(_13_)=0.0092, p=0.9928) and **K** The average duration of struggle bouts across acute and repeated stress (Paired t-test: t(_12_)=0.5451, p=0.5966). Data represented as mean± SEM. *p < 0.05, **p < 0.01.

Having established a stress-recruited, functional projection, we then asked whether its activity patterns across acute and repeated stress diverge from the bulk aBLA. We applied the same experimental and analytical approach used in Figure 4. On Days 1 and 5, we recorded GCaMP signals from this projection-defined aBLA population in mice during the one-hour exposure to restraint stress (Figure 5C,D). Average GCaMP activity in the aBLA-mid-insula circuit robustly increased after the onset of a struggle bout (Figure 5E-G) with similar magnitude during acute and repeated restraint stress (Figure 5H). Acute stress produces a delayed increase in GCaMP after the onset of a struggle bout, whereas repeated stress induced a pronounced leftward shift toward the onset of a struggle bout (Figure 5I), an effect that was notably absent in bulk aBLA signal (Figure 4). Across both *in vivo* cohorts, the total number and average duration of struggle bouts (Figure 5J-K) were comparable between acute and repeated stress. This dissociation identifies the circuit, rather than the entire region, as the substrate for refining and encoding the stress response over time.

### Stress-induced re-organization of the salience network associated regions in the mouse brain

The insula and BLA are pivotal nodes of the salience network across species (*6*, *7*). To expand on our circuit findings, we tested whether the circuit-level refinement translates into larger salience network changes across acute and repeated stress, using a within-subject design to measure neuronal activation after acute (FosTRAP) and repeated (c-Fos IHC) stress. We generated a single brain network for the acute and, separately, chronic stress conditions. Regions associated with the salience network in mice were included as nodes (*46*, *47*). Network edges were defined according to regional acute stress co-expression across all mice within each condition (Figure 6A). Co-expression was quantified by Pearson correlation coefficient between each pair of regions for acute and repeated stress conditions, resulting in a single correlation matrix for each condition (Figure 6B-C). Positive Pearson *r* values were retained and used as weighted edges in brain network models for the acute stress network (Figure 6D) and repeated stress network (Figure 6E). Global efficiency was calculated at the network and node levels for both acute and repeated stress. The network from repeated stress had substantially higher global efficiency than the network from acute stress (Figure 6F-G). Together, these data suggest repeated stress exposure promotes greater integration between salience-related nodes.

**Figure 6:**
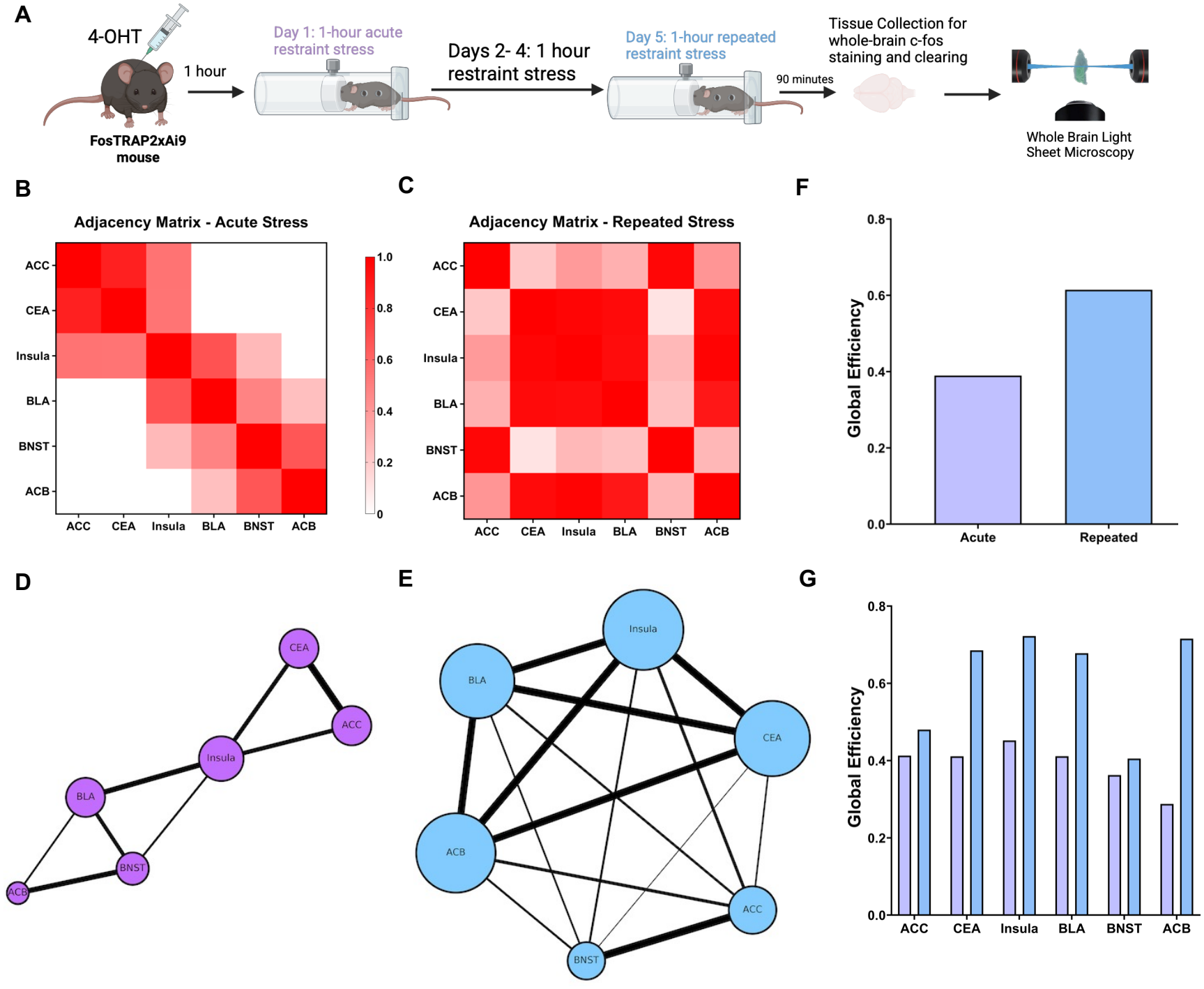
Reorganization of the salience network-associated regions during acute and repeated stress. **A** Experimental scheme: FosTRAP2xAi9 mice (n=4; m:1, f:3) were TRAPed during the first one-hour restraint stress session. Mice underwent four additional restraint stress sessions. Brains were collected after the last one-hour restraint stress session and processed for whole-brain labeling with c-Fos and imaging. **B** Pearson correlation matrix for Acute (c-Fos) stress to determine functional connectivity between the regions. **C** Pearson correlation matrix for repeated (c-Fos) stress to determine functional connectivity between the regions. **D** Network organization during acute stress. **E** Network organization during repeated stress. Each node represents a region associated with the salience network. Each edge represents the strength of the correlation between the two nodes. **F** Analysis of the global efficiency metric revealed increased global efficiency at the network level with repeated stress. **G** Global efficiency comparison between each node during acute and repeated stress.

## DISCUSSION

This study isolated, characterized, and manipulated a stress-activated neuronal ensemble in the mid-insula that shapes specific affective behavioral states. This predominantly non-GABAergic ensemble does not overlap with, but rather forms functional synapses onto, the stress-sensitive mid-insula-BNST projection neurons, thereby elucidating a stress-sensitive local microcircuit and supporting the notion that this distinct ensemble encodes and relays negative emotional states. Whole-brain mapping identified upstream inputs onto the mid-insular stress ensemble, revealing the aBLA as a prominent source of afferents. In examining the neural dynamics of the aBLA-mid-insula circuit during acute and repeated stressors, we uncovered robust stress-induced plasticity within this circuit over time. Notably, aBLA-mid-insula neuron signal shifted closer to the onset of an active struggling bout with repeated stress exposure, an effect that is absent at the broader aBLA population level. This uncovers a key circuit-level plasticity signature that encodes stress history, rather than a single stress exposure. Collectively, this work identifies a distinct circuit that regulates stress-related behaviors and shows how stress history is encoded and sharpened at the circuit level, underscoring the value of blending an ensemble-based framework with functional circuit characterization to uncover regulators of negative emotional states.

### A mid-insular stress ensemble is re-engaged during subsequent negative affective states

Restraint stress reliably recruits the autonomic stress response, increasing corticosterone expression (*48*) and negative affect-like behaviors (*19*, *49*). We identified a mid-insular ensemble recruited by acute restraint stress, which we then targeted to reduce subsequent negative affect-like behaviors. Chemogenetically inhibiting the mid-insular stress ensemble did not uniformly decrease negative affect but instead produced divergent, modality-dependent effects, suggesting a complex role for the ensemble in tuning and encoding stress. Indeed, the stress ensemble does not function in isolation. Whole-brain mapping of the mid-insular stress ensemble afferents reveals upstream regions that may shape stress-related activity in the mid-insula and ultimately contribute to the observed phenotypes. Several sensory processing regions, including the somatomotor cortex, piriform areas of the olfactory bulb, and gustatory areas, send dense projections to the mid-insular stress ensemble. Projections from sensory cortical regions to the insula regulate stress responses by integrating external sensory information with internal physiological states (*13*, *50*, *51*). Inhibiting the stress ensemble in the mid-insula may disrupt the integration of sensory inputs during stress processing, therefore altering negative affect-like behaviors that rely on sensory cues. Ensemble inhibition increased acoustic startle response, typically interpreted as increased negative affect. However, insular resection leads to auditory hyperawareness (*52*), and inhibiting the stress ensemble may instead increase sensitivity to the tone, suggesting that this population gates behavioral responses to salient auditory stimuli. The insula also projects to the periaqueductal gray, a hub of top-down pain modulation (*53*). The reduced footshock startle following mid-insular stress ensemble inhibition may reflect decreased drive to downstream pain circuits, ultimately raising the nociceptive threshold. Because this study pooled male and female mice and was not powered to resolve sex differences, the insula’s role in individual variability in stress-induced behavior, including sex as a contributor, warrants direct testing in future studies.

Another interpretation that links the phenotypes across behavioral tests is that a common upstream input bidirectionally encodes stress, thereby controlling the insula stress ensemble. The mid-insula stress ensemble was densely innervated by the aBLA. As a key node in stress processing, the BLA integrates sensory input across all modalities (*54*) and, through widespread, heterogeneous projections, drives complex stress-related behaviors (*55*). Thus, the aBLA-projecting mid-insular neurons may gather sensory and emotional information during stress and then integrate and relay it to the mid-insula, a region central to interoceptive processing.

### The mid-insula stress ensemble forms a microcircuit that regulates BNST-projecting mid-insula cells

The limited overlap between mid-insula stress ensembles and BNST-projecting mid-insula cells was unexpected, as these neurons are recruited during stress and post-stress avoidance behavior (*12*, *14*). This dissociation likely reflects differences in what each activity proxy metric captures. FosTRAP labels neurons that cross the threshold for activity-dependent *fos* transcription, whereas population-level calcium (GCaMP) activity can rise without inducing *fos* transcription. Consistent with this interpretation, evoking stress ensemble activity with ChR2 produced a reliable monosynaptic excitatory response in mid-insula-BNST cells, the mid-insula stress ensemble forms functional excitatory synapses onto the BNST-projecting mid-insula cells. Interestingly, GABA_A_R antagonism increased the oEPSC amplitude while blocking AMPA and NMDA receptors abolished the signal. These findings suggest a direct excitatory synaptic connection and an indirect feedforward regulatory mechanism, possibly driven by local GABA interneurons. The feedforward inhibition onto mid-insula-BNST cells offers a candidate mechanism for this dissociation, as inhibitory gating could keep these cells’ output below the threshold for *fos* induction even while they receive ensemble-driven excitatory input. Because the activity data and ensemble-labeling are from separate studies, we interpret this as parsimonious integration and not a true dissociation. Together, these data support a convergent model in which the mid-insular stress ensemble does not directly project to the BNST but instead exerts functional control over BNST-projecting cells through a local microcircuit, engaging feedforward inhibition as a “circuit breaker” for mid-insula-BNST circuit output. With this nuanced, heterogeneous organization of a stress-responsive local insula microcircuit posited, identifying the intermediate interneuron and validating its role as this circuit breaker is an important next step.

### The aBLA-mid-insula circuit as a circuit signature of repeated stress encoding

BLA projections are functionally projection-specific (*44*), and BLA terminal inhibition in the insula reduces social interaction following social stress (*39*), implicating the BLA in conveying salient information to the insula. The BLA mediates adaptation to chronic and repeated stress that drive lasting behavioral changes (*56*, *57*), thus we asked how the aBLA-mid-insula pathway responds across repeated stress. The stress-responsive aBLA cells projecting to the mid-insula are robustly recruited across acute and repeated stress. Peak amplitude remained stable across exposures, suggesting that the aBLA drive to the mid-insula is maintained across multiple stress experiences, similar to that observed in bulk aBLA activity. This contrasts with other BLA outputs, namely increased BLA-BNST and suppressed BLA-NAcc activity following prior chronic stress (*58*), highlighting the projection-specific nature of stress adaptation and suggesting that distinct BLA projections are differentially scaled by repeated stress.

Adaptation in the aBLA-mid-insula circuit was temporal rather than amplitude based. While the peak activity was maintained, the latency to peak activity decreased with repeated stress. This accelerated increase in signal suggests that this circuit is slower to engage during a novel stress experience but accelerates recruitment with repeated exposure, fitting with the BLA’s role in stimuli evaluation, salience assignment, and learning (*59–62*). Since our efferent terminal tracing revealed that mid-insula-projecting aBLA neurons also innervate other amygdalar subregions, the faster response may reflect reduced need for extensive evaluation and network integration once the stressor is no longer novel. Notably, active coping behavior remained unchanged, indicating that this temporal adaptation was neural rather than behavioral. Our network analysis supports this interpretation, revealing greater global efficiency among salience network-associated regions following repeated restraint stress, suggesting enhanced integration of aversive stimuli.

Together, these findings identify a circuit-level signature of stress history that emerges in the aBLA-mid-insula pathway and the broader salience network before any change in behavior, raising the possibility that circuit timing encodes and indexes prior stress exposure before explicit phenotypes emerge.

## AUTHOR CONTRIBUTIONS

Design and Conceptualization: A.B.B and S.W.C. Data Collection: A.B.B, T.L.A, J.R.L, and B.M.W. Data Analysis and Visualization: A.B.B, C.C.M, P.J.L, A.S.L, AND S.W.C. Manuscript Preparation: A.B.B and S.W.C

## AI DISCLOSURE

Copilot (Microsoft) and Grammarly were used for copyediting, grammar, and spell checking author-generated text. AI was not used to generate any new text. Authors reviewed all output before including any edits into the manuscript.

## DATA AVAILABILITY

The data that support the findings of this study will be made available from the corresponding author upon reasonable request. All data will be deposited in a public repository at the time of publication.

## CODE AVAILABILITY

The code used to time-lock photometry signals to behavioral events using MATLAB and R was previously described in (*14*) and available at https://github.com/samcentanni/Luchsinger-et-al-2021. The video acquisition pipeline was previously described in (*22*) and available at https://github.com/alexcwsmith/PiRATeMC. Network analysis was performed using the Brain Connectivity Toolbox (*28*).

## REFERENCES

1. F. S. Dhabhar, The short-term stress response – Mother nature’s mechanism for enhancing protection and performance under conditions of threat, challenge, and opportunity. Front. Neuroendocrinol. 49, 175–192 (2018).

2. R. G. Marchon, C. T. Ribeiro, W. S. Costa, F. J. B. Sampaio, M. A. Pereira-Sampaio, D. B. de Souza, Immediate and Late Effects of Stress on Kidneys of Prepubertal and Adult Rats. Kidney Blood Press. Res. 43, 1919–1926 (2018).

3. A. Rosengren, S. Hawken, S. Ôunpuu, K. Sliwa, M. Zubaid, W. A. Almahmeed, K. N. Blackett, C. Sitthi-amorn, H. Sato, S. Yusuf, Association of psychosocial risk factors with risk of acute myocardial infarction in 11 119 cases and 13 648 controls from 52 countries (the INTERHEART study): case-control study. The Lancet 364, 953–962 (2004).

4. K. G. Lockwood, L. Peddie, A. D. Crosswell, B. A. Hives, N. Slopen, D. M. Almeida, E. Puterman, Effects of Chronic Burden Across Multiple Domains and Experiences of Daily Stressors on Negative Affect. Annals of Behavioral Medicine 56, 1056–1067 (2022).

5. N. Daviu, M. R. Bruchas, B. Moghaddam, C. Sandi, A. Beyeler, Neurobiological links between stress and anxiety. Neurobiol. Stress 11, 100191 (2019).

6. V. Menon, L. Q. Uddin, Saliency, switching, attention and control: a network model of insula function. Brain Struct. Funct. 214, 655–667 (2010).

7. W. W. Seeley, V. Menon, A. F. Schatzberg, J. Keller, G. H. Glover, H. Kenna, A. L. Reiss, M. D. Greicius, Dissociable Intrinsic Connectivity Networks for Salience Processing and Executive Control. The Journal of Neuroscience 27, 2349–2356 (2007).

8. C. Nicolas, A. Ju, Y. Wu, H. Eldirdiri, S. Delcasso, Y. Couderc, C. Fornari, A. Mitra, L. Supiot, A. Vérité, M. Masson, S. Rodriguez-Rozada, D. Jacky, J. S. Wiegert, A. Beyeler, Linking emotional valence and anxiety in a mouse insula-amygdala circuit. Nat. Commun. 14, 5073 (2023).

9. P. R. Szeszko, R. Yehuda, Magnetic resonance imaging predictors of psychotherapy treatment response in post-traumatic stress disorder: A role for the salience network. Psychiatry Res. 277, 52–57 (2019).

10. M. E. Thomason, J. P. Hamilton, I. H. Gotlib, Stress-induced activation of the HPA axis predicts connectivity between subgenual cingulate and salience network during rest in adolescents. Journal of Child Psychology and Psychiatry 52, 1026–1034 (2011).

11. S. W. Centanni, A. C. Janes, D. L. Haggerty, B. Atwood, F. W. Hopf, Better living through understanding the insula: Why subregions can make all the difference. Neuropharmacology 198, 108765 (2021).

12. B. M. Williams, J. R. Little, S. W. Centanni, Association of stress-sensitive mid-insula activity with alcohol drinking and negative affect-like behavior during abstinence in mice. Neuropharmacology 289, 110859 (2026).

13. T. L. Adkins, A. L. Salazar, J. R. Little, E. C. Howard, S. W. Centanni, The S1–insula Circuit Differentially Modulates Alcohol Drinking and Aversive Behavior in Mice. The Journal of Neuroscience 46, e1588252026 (2026).

14. J. R. Luchsinger, T. L. Fetterly, K. M. Williford, G. J. Salimando, M. A. Doyle, J. Maldonado, R. B. Simerly, D. G. Winder, S. W. Centanni, Delineation of an insula-BNST circuit engaged by struggling behavior that regulates avoidance in mice. Nat. Commun. 12, 3561 (2021).

15. T. M. Moschak, X. Wang, R. M. Carelli, A Neuronal Ensemble in the Rostral Agranular Insula Tracks Cocaine-Induced Devaluation of Natural Reward and Predicts Cocaine Seeking. The Journal of Neuroscience 38, 8463–8472 (2018).

16. I. Miura, M. Sato, E. T. N. Overton, N. Kunori, J. Nakai, T. Kawamata, N. Nakai, T. Takumi, Encoding of social exploration by neural ensembles in the insular cortex. PLoS Biol. 18, e3000584 (2020).

17. T. Koren, R. Yifa, M. Amer, M. Krot, N. Boshnak, T. L. Ben-Shaanan, H. Azulay-Debby, I. Zalayat, E. Avishai, H. Hajjo, M. Schiller, H. Haykin, B. Korin, D. Farfara, F. Hakim, O. Kobiler, K. Rosenblum, A. Rolls, Insular cortex neurons encode and retrieve specific immune responses. Cell 184, 5902–5915.e17 (2021).

18. Q. Wang, J.-J. Zhu, L. Wang, Y.-P. Kan, Y.-M. Liu, Y.-J. Wu, X. Gu, X. Yi, Z.-J. Lin, Q. Wang, J.-F. Lu, Q. Jiang, Y. Li, M.-G. Liu, N.-J. Xu, M. X. Zhu, L.-Y. Wang, S. Zhang, W.-G. Li, T.-L. Xu, Insular cortical circuits as an executive gateway to decipher threat or extinction memory via distinct subcortical pathways. Nat. Commun. 13, 5540 (2022).

19. H. Sun, Z. Qiu, X. Liu, Y. Li, X. Zhao, Y. Zhou, Q. Guo, K. Wu, J. Ma, J. Chen, J.-L. Cao, S. An, Stress ensemble in the BNST mediates comorbid anxiety and sleep disruption. Sci. Adv. 12 (2026).

20. J.-A. Balouek, C. A. Mclain, A. R. Minerva, R. L. Rashford, S. N. Bennett, F. D. Rogers, C. J. Peña, Reactivation of Early-Life Stress-Sensitive Neuronal Ensembles Contributes to Lifelong Stress Hypersensitivity. The Journal of Neuroscience 43, 5996–6009 (2023).

21. Y. You, C.-T. Lv, P.-T. Ni, S.-J. Wang, L. Liu, Y.-T. Song, Z. Hui, Y. Huang, Y. Liu, K. Tong, J.-R. Hao, N. Sun, J.-L. Cao, C. Gao, Amygdala stress-responsive ensembles mediate distinct susceptibility to negative stress-induced remote depression in adolescent and adult mice. Cell Rep. 45, 117281 (2026).

22. S. W. Centanni, A. C. W. Smith, PiRATeMC: A highly flexible, scalable, and low-cost system for obtaining high quality video recordings for behavioral neuroscience. Addiction Neuroscience 8, 100108 (2023).

23. A. Mathis, P. Mamidanna, K. M. Cury, T. Abe, V. N. Murthy, M. W. Mathis, M. Bethge, DeepLabCut: markerless pose estimation of user-defined body parts with deep learning. Nat. Neurosci. 21, 1281–1289 (2018).

24. A. B. Buch, A. L. Shipman, N. J. Azzarello, A. W. Zhou, S. W. Centanni, Single prolonged stress in mice: interactions between alcohol drinking, negative affect, and fear learning. Psychopharmacology (Berl)., doi: 10.1007/s00213-025-06968-8 (2025).

25. D. R. Britton, K. T. Britton, A sensitive open field measure of anxiolytic drug activity. Pharmacol. Biochem. Behav. 15, 577–582 (1981).

26. S. W. Centanni, B. D. Morris, J. R. Luchsinger, G. Bedse, T. L. Fetterly, S. Patel, D. G. Winder, Endocannabinoid control of the insular-bed nucleus of the stria terminalis circuit regulates negative affective behavior associated with alcohol abstinence. Neuropsychopharmacology 44, 526–537 (2019).

27. Y.-G. Park, C. H. Sohn, R. Chen, M. McCue, D. H. Yun, G. T. Drummond, T. Ku, N. B. Evans, H. C. Oak, W. Trieu, H. Choi, X. Jin, V. Lilascharoen, J. Wang, M. C. Truttmann, H. W. Qi, H. L. Ploegh, T. R. Golub, S.-C. Chen, M. P. Frosch, H. J. Kulik, B. K. Lim, K. Chung, Protection of tissue physicochemical properties using polyfunctional crosslinkers. Nat. Biotechnol., doi: 10.1038/nbt.4281 (2018).

28. M. Rubinov, O. Sporns, Complex network measures of brain connectivity: Uses and interpretations. Neuroimage 52, 1059–1069 (2010).

29. C. J. Guenthner, K. Miyamichi, H. H. Yang, H. C. Heller, L. Luo, Permanent Genetic Access to Transiently Active Neurons via TRAP: Targeted Recombination in Active Populations. Neuron 78, 773–784 (2013).

30. K. R. Melia, A. E. Ryabinin, K. P. Corodimas, M. C. Wilson, J. E. LeDoux, Hippocampal-dependent learning and experience-dependent activation of the hippocampus are preferentially disrupted by ethanol. Neuroscience 74, 313–322 (1996).

31. N. Grissom, W. Kerr, S. Bhatnagar, Struggling behavior during restraint is regulated by stress experience. Behavioural Brain Research 191, 219–226 (2008).

32. S. Patel, C. T. Roelke, D. J. Rademacher, C. J. Hillard, Inhibition of restraint stress-induced neural and behavioural activation by endogenous cannabinoid signalling. European Journal of Neuroscience 21, 1057–1069 (2005).

33. A. Blasco-Serra, E. M. González-Soler, A. Cervera-Ferri, V. Teruel-Martí, A. A. Valverde-Navarro, A standardization of the Novelty-Suppressed Feeding Test protocol in rats. Neurosci. Lett. 658, 73–78 (2017).

34. A. M. Milde, H. Sundberg, A. G. RØseth, R. Murison, Proactive Sensitizing Effects of Acute Stress on Acoustic Startle Responses and Experimentally Induced Colitis in Rats: Relationship to Corticosterone. Stress 6, 49–57 (2003).

35. L. Petreanu, D. Huber, A. Sobczyk, K. Svoboda, Channelrhodopsin-2–assisted circuit mapping of long-range callosal projections. Nat. Neurosci. 10, 663–668 (2007).

36. J. Dimidschstein, Q. Chen, R. Tremblay, S. L. Rogers, G.-A. Saldi, L. Guo, Q. Xu, R. Liu, C. Lu, J. Chu, J. S. Grimley, A.-R. Krostag, A. Kaykas, M. C. Avery, M. S. Rashid, M. Baek, A. L. Jacob, G. B. Smith, D. E. Wilson, G. Kosche, I. Kruglikov, T. Rusielewicz, V. C. Kotak, T. M. Mowery, S. A. Anderson, E. M. Callaway, J. S. Dasen, D. Fitzpatrick, V. Fossati, M. A. Long, S. Noggle, J. H. Reynolds, D. H. Sanes, B. Rudy, G. Feng, G. Fishell, A viral strategy for targeting and manipulating interneurons across vertebrate species. Nat. Neurosci. 19, 1743–1749 (2016).

37. T. J. Sajdyk, A. Shekhar, Excitatory amino acid receptors in the basolateral amygdala regulate anxiety responses in the social interaction test. Brain Res. 764, 262–264 (1997).

38. M. Kim, S. Campeau, W. A. Falls, M. Davis, Infusion of the non-NMDA receptor antagonist CNQX into the amygdala blocks the expression of fear-potentiated startle. Behav. Neural Biol. 59, 5–8 (1993).

39. A. Djerdjaj, A. J. Ng, N. S. Rieger, J. P. Christianson, The basolateral amygdala to posterior insular cortex tract is necessary for social interaction with stressed juvenile rats. Behavioural Brain Research 435, 114050 (2022).

40. E. Gil-Lievana, I. Balderas, P. Moreno-Castilla, J. Luis-Islas, R. A. McDevitt, F. Tecuapetla, R. Gutierrez, A. Bonci, F. Bermúdez-Rattoni, Glutamatergic basolateral amygdala to anterior insular cortex circuitry maintains rewarding contextual memory. *Commun*. Biol. 3, 139 (2020).

41. H. Kayyal, A. Yiannakas, S. Kolatt Chandran, M. Khamaisy, V. Sharma, K. Rosenblum, Activity of Insula to Basolateral Amygdala Projecting Neurons is Necessary and Sufficient for Taste Valence Representation. The Journal of Neuroscience 39, 9369–9382 (2019).

42. R. J. Aukema, G. N. Petrie, A. K. Matarasso, S. L. Baglot, L. A. Molina, T. Füzesi, S. Kadhim, A. S. Nastase, I. Rodriguez Reyes, J. S. Bains, M. Morena, M. R. Bruchas, M. N. Hill, Identification of a stress-responsive subregion of the basolateral amygdala in male rats. Neuropsychopharmacology 49, 1989–1999 (2024).

43. S. Di, C. A. Itoga, M. O. Fisher, J. Solomonow, E. A. Roltsch, N. W. Gilpin, J. G. Tasker, Acute Stress Suppresses Synaptic Inhibition and Increases Anxiety via Endocannabinoid Release in the Basolateral Amygdala. Journal of Neuroscience 36, 8461–8470 (2016).

44. M. Pignatelli, A. Beyeler, Valence coding in amygdala circuits. Curr. Opin. Behav. Sci. 26, 97–106 (2019).

45. X. Zhang, B. Li, Population coding of valence in the basolateral amygdala. Nat. Commun. 9, 5195 (2018).

46. F. Mandino, R. M. Vrooman, H. E. Foo, L. Y. Yeow, T. A. W. Bolton, P. Salvan, C. L. Teoh, C. Y. Lee, A. Beauchamp, S. Luo, R. Bi, J. Zhang, G. H. T. Lim, N. Low, J. Sallet, J. Gigg, J. P. Lerch, R. B. Mars, M. Olivo, Y. Fu, J. Grandjean, A triple-network organization for the mouse brain. Mol. Psychiatry 27, 865–872 (2022).

47. F. Sforazzini, A. J. Schwarz, A. Galbusera, A. Bifone, A. Gozzi, Distributed BOLD and CBV-weighted resting-state networks in the mouse brain. Neuroimage 87, 403–415 (2014).

48. R. B. S. Harris, T. D. Mitchell, J. Simpson, S. M. Redmann, B. D. Youngblood, D. H. Ryan, Weight loss in rats exposed to repeated acute restraint stress is independent of energy or leptin status. *American Journal of Physiology-Regulatory*, Integrative and Comparative Physiology 282, R77–R88 (2002).

49. C. Chotiwat, R. B. S. Harris, Increased anxiety-like behavior during the post-stress period in mice exposed to repeated restraint stress. Horm. Behav. 50, 489–495 (2006).

50. D. N. Adank, A. Taylor, Y. Quan, T. G. Freels, M. A. Doyle, J. R. Luchsinger, D. G. Winder, Insular Somatostatin Interneurons Are Targeted by Motor Cortex Efferents and Modulate Affective States. Biological Psychiatry Global Open Science 6, 100728 (2026).

51. Y. Livneh, M. L. Andermann, Cellular activity in insular cortex across seconds to hours: Sensations and predictions of bodily states. Neuron 109, 3576–3593 (2021).

52. L. Q. Uddin, J. S. Nomi, B. Hébert-Seropian, J. Ghaziri, O. Boucher, Structure and Function of the Human Insula. Journal of Clinical Neurophysiology 34, 300–306 (2017).

53. D. Liang, C. Labrakakis, Multiple Posterior Insula Projections to the Brainstem Descending Pain Modulatory System. Int. J. Mol. Sci. 25 (2024).

54. J. LeDoux, The amygdala. Current Biology 17, R868–R874 (2007).

55. R. J. Aukema, G. N. Petrie, B. K. Lau, L. T. Seabrook, S. L. Baglot, J. P. Christianson, J. S. Bains, M. Morena, S. L. Borgland, M. N. Hill, A network of basolateral amygdala projection neurons contributes to stress-induced activation of the hypothalamic-pituitary-adrenal axis. Sci. Adv. 11 (2025).

56. S. R. Blume, M. Padival, J. H. Urban, J. A. Rosenkranz, Disruptive effects of repeated stress on basolateral amygdala neurons and fear behavior across the estrous cycle in rats. Sci. Rep. 9, 12292 (2019).

57. W. Zhang, J. A. Rosenkranz, Repeated restraint stress enhances cue-elicited conditioned freezing and impairs acquisition of extinction in an age-dependent manner. Behavioural Brain Research 248, 12–24 (2013).

58. P. Antonoudiou, B. T. Stone, P. L. W. Colmers, A. Evans-Strong, E. Teboul, N. L. Walton, G. L. Weiss, J. Maguire, Experience-dependent information routing through the basolateral amygdala shapes behavioral outcomes. Cell Rep. 43, 114489 (2024).

59. M. A. Brickner, W. E. Szot, A. R. Wolff, M. J. Thomas, B. T. Saunders, Basolateral amygdala dopamine transmits emotional salience. Nat. Commun. 17, 7623 (2026).

60. P.-K. O’Neill, F. Gore, C. D. Salzman, Basolateral amygdala circuitry in positive and negative valence. Curr. Opin. Neurobiol. 49, 175–183 (2018).

61. J. J. Paton, M. A. Belova, S. E. Morrison, C. D. Salzman, The primate amygdala represents the positive and negative value of visual stimuli during learning. Nature 439, 865–870 (2006).

62. A. Beyeler, P. Namburi, G. F. Glober, C. Simonnet, G. G. Calhoon, G. F. Conyers, R. Luck, C. P. Wildes, K. M. Tye, Divergent Routing of Positive and Negative Information from the Amygdala during Memory Retrieval. Neuron 90, 348–361 (2016).

