## Supplemental Materials for "An insular stress ensemble and its basolateral amygdala afferents in stress encoding"


Aditi B. Buch *et al.*

*Corresponding author
Samuel W. Centanni, PhD
Email: Samuel.Centanni@wfusm.edu


**This PDF file includes:**

Figs. S1 to S2

Extended Methods

### SUPPLEMENTAL FIGURES

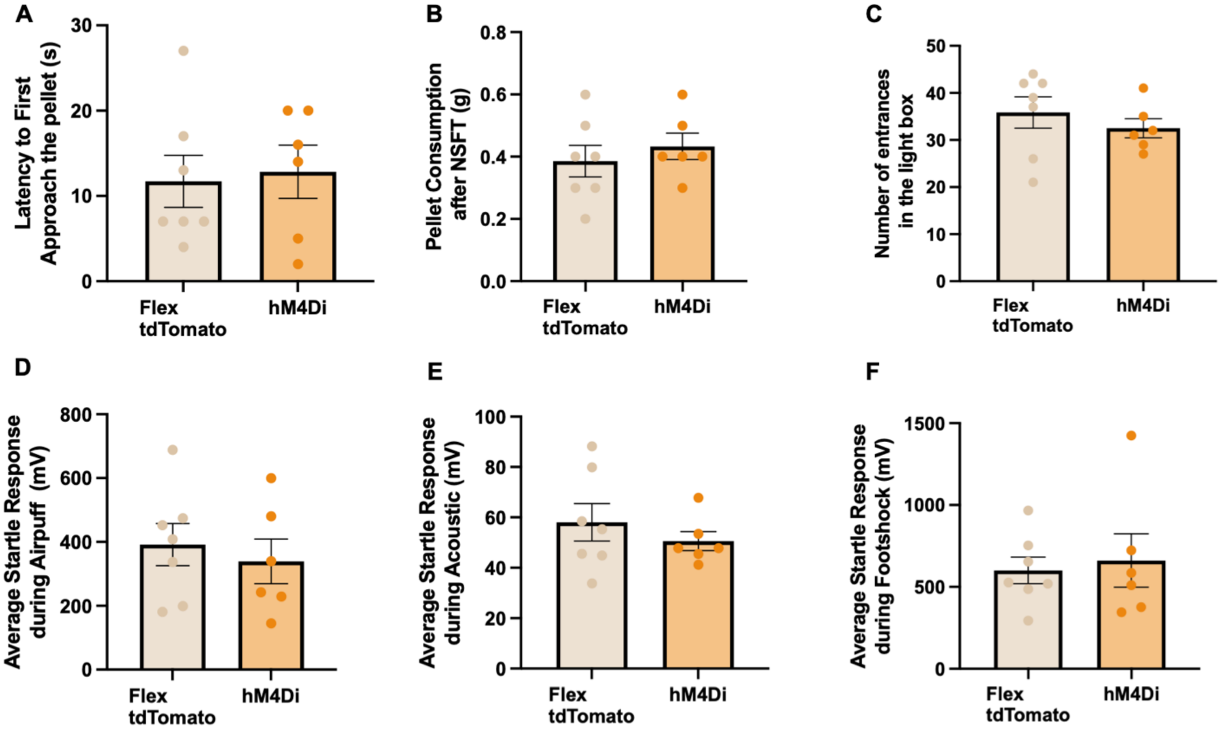



**Supplemental Figure 1: Additional negative affect-associated behaviors are not altered after mid-insular stress ensemble hM4Di activation.** **A-C** Chemogenetic inhibition (hM4Di) of the mid-insular stress ensemble during **A** Latency to first approach the food pellet on Novelty Suppressed Feeding Test (unpaired t-test: $t_{(11)}=0.255$, $p=0.8031$), **B** Food consumption in the homecage after NSFT (unpaired t-test: $t_{(11)}=0.705$, $p=0.4952$), and **C** Number of light entries during the Light-Dark Box test (unpaired t-test: $t_{(11)}=0.821$, $p=0.4291$). **D-F** Out of the three startle responses tested, **D** hM4Di in the mid-insula stress ensemble during airpuff startle response (unpaired t-test: $t_{(11)}=0.541$, $p=0\ 0.5992$), **E** acoustic startle response (unpaired t-test: $t_{(11)}=0.846$, $p=0.4153$), and **F** footshock startle response (unpaired t-test: $t_{(11)}=0.349$, $p=0.7330$). Data represented as mean± SEM.

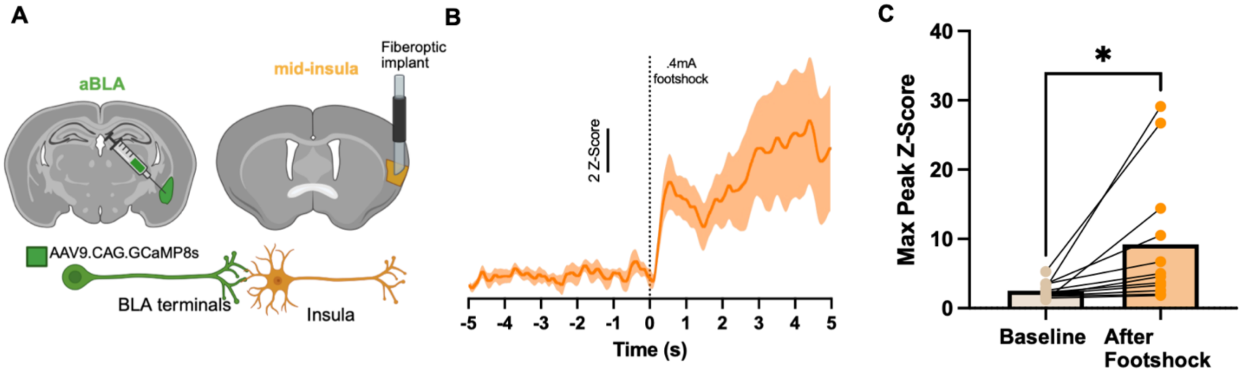


**Supplemental Figure 2: aBLA-mid-insula circuit is functionally active during a mild footshock presentation.** **A** Experimental Timeline. Four mice were injected with the AAV9.CAG.GCaMP8s in the right aBLA, and a fiber optic implant was lowered into the right mid-insula. **B** Three presentations of .4mA footshocks were administered. GCaMP activity was time locked to onset of the footshocked and averaged. GCaMP activity in the aBLA terminals within the mid-insula increased at the onset mild footshock. **C** comparison of max GCaMP fluorescence during the 5 second window before the shock relative to the 5 seconds after the shock (Paired t-test: $t_{(11)}=2.627$, $p=0.0235$). Data represented as mean ± SEM. $*p < 0.05$.

### EXTENDED METHODS

#### *Stereotaxic Surgeries*

C57BL/6J (*Jax 000664*), FosTRAP$^{2A\text{-}iCreERT2}$ *(Jax 030323)*, and FosTRAP$^{2A\text{-}iCreERT2}$ crossed with Ai9(RCL-tdT) (*Jax 007909*) reporter mice were obtained from The Jackson Laboratory. Mice (>7 weeks old) were anesthetized with isoflurane (3% initial dose, 1.5% maintenance dose) for intracranial recombinant AAV injection and fiberoptic cannula implant surgeries, using a Stoelting Digital Stereotaxic Instrument. Mice were injected with 300 nL of the indicated AAV at a rate of 50 nL/min driven by a Micro4 MicroSyringe pump (World Precision Instruments) into the specified region. The needle (World Precision Instruments Nanofil syringe fitted with a Nanofil 33 G Blunt Needle) remained in place for an additional 5 minutes. All mice recovered for at least 3 weeks before further experimentation. Injection and implantation sites included mid-insular cortex (from Bregma: AP = 0.02, ML ± 3.80, DV = −4.20), aBLA (from Bregma: AP =-1.2, ML = ± 3.10, DV = -4.75), and BNST (from Bregma: AP = +0.20, ML = -2.13 (right); -0.63 (left), DV = -3.88). All mice received 5 mg/kg injections of meloxicam once a day for two days following surgery.

#### *Reagents*

All viruses were used as received from Addgene. Mice received stereotaxic injections of the following AAVs: AAV1-syn-jGCaMP8f-WPRE (#162376-AAV1) and AAV9-CAG-jGCaMP8s-WPRE (#179256-AAV9) into the right anterior basolateral amygdala (aBLA), AAVrg CAG jGCaMP8f WPRE (#179254-AAVrg) (right mid-insula) (*in vivo* fiber photometry), AAV5-FLEX tdTomato (#28306-AAV5) bilaterally in the mid-insula (ensemble detection), AAV5-hSyn-DIO-hM4D(Gi)-mCherry (#44362-AAV5) bilaterally in the mid-insula (ensemble inhibition), AAVrg-CAG-tdTomato (#59462-AAVrg) bilaterally in the mid-insula and rgEGFP in the BNST (#50465-AAVrg) (light sheet tracing), and AAVrg.CAG.tdTomato (#59462-AAVrg) bilaterally into the dBNST, AAV1.hSyn1(S).FLEX.tdTomato.T2A.SypEFGP (#51509-AAV1) in the right aBLA and AAV.hSyn.Cre.WPRE.hGH -AAV Retrograde (#105553-AAVrg) in the right mid-insula (synaptophysin tracing), and AAV.hSyn.hChr2.H134R.EYFP (#26973-AAV526973-AAV5) bilaterally in the mid-insula (CRACM). For TRAP, 4-Hydroxitamoxifin (4-OHT) (Sigma-Aldrich H6278) was dissolved in 1.25mL of DMSO to yield a 40mg/mL 4-OHT stock solution that was stored at -20 °C. On the day of the experiment, 50 µL of the stock 4-OHT was diluted further with Tween80 to yield a working solution of 2 mg/mL 4-OHT in 5% DMSO and 2% Tween80. A working solution of 4-OHT was injected (30mg/kg or 50mg/kg, i.p.) within 60 minutes of preparation (stress TRAPing). For chemogenic inhibition of the mid-insular stress ensembles, mice received the DREADD agonist, deschloroclozapine (DCZ) (Hello Bio HB9126), 30 minutes prior to testing (.5mg/kg, i.p.).

##### *Chronic optical fiber implantation procedures.*

Once exposed, the skull was etched with a gel etchant (Kerr Dental). One stainless-steel mounting screw (PlasticsOne) was installed in the ipsilateral parietal plate posterior to the implant site. Once the implant was inserted into the aBLA (from Bregma: AP = -1.2, ML = ±3.10, DV = -4.65), it was bonded using Optibond primer and adhesive, which were then cured with UV light. Herculite enamel was molded around the screw, implant, and skull. The enamel was then cured with UV light. The mono fiberoptic cannula (Doric Lenses) was tested prior to implantation to confirm expression, ensure >90% power output, and habituate the animals to the fiberoptic cannula.

##### *In Vivo Fiber Photometry*

Fiber photometry was conducted as previously described (*1*) using a RZ10X fiber photometry system paired with the Synapse acquisition software (Tucker-Davis Technologies). Two wavelengths, 405 nm (isosbestic control) and 465 nm (GCaMP), were emitted to a fluorescence mini cube with six ports and a built-in detector head (Doric Lenses). The 405 nm wavelength was modulated at 210 Hz, and the 465 nm wavelength was modulated at 330 Hz. The wavelengths were directed through a low-autofluorescence fiberoptic patch cord (Doric). The fiber patch cord (Doric Lenses) was connected to the fiberoptic cannula implanted into the aBLA (5mm length, 400/430 μm I/OD, 0.66 NA, 2.5mm diameter; Doric Lenses). Power output was maintained at 10 mA with a DC offset of 5 mA for both wavelengths. Mice without discernible signals were excluded from the study. MATLAB scripts from TDT were used to fit the 405 nm signal to the 465 nm signal using linear regression. Fiber-optic implants and viral placements were histologically verified; any animals that did not meet the standard were excluded from analysis.

##### *Novelty Suppressed Feeding Test (NSFT)*

The novelty suppressed feeding test (NSFT) was conducted as previously described (*2*, *3*). Mice were food-restricted for the 48 hours leading up to the test. Food access was granted for a 2-hour period, 23-25 hours prior to NSFT. Mice were weighed prior to testing to ensure weight loss was not >80% of their free feeding weight. Forty-eight hours into NSFT, mice were placed in an open arena (San Diego Instruments, San Diego, CA, USA; 50cm x 50cm) with bedding and a food pellet at the center of the brightly lit apparatus (300 lux). Latency to eat was measured as the amount of time elapsed before the subject took a bite of the food pellet. The latency to eat was assessed in real time by the experimenter and reanalyzed through video recording after the experiment by an observer blinded to experimental conditions. Mice were removed immediately after the first bite and returned to their home cage with a pre-weighed food pellet. After 10 minutes, the food pellet was reweighed to determine home cage consumption.

##### *Marble Burying*

Mice were placed individually into a new cage with approximately 3cm of clean, fresh bedding, and given two hours to acclimate to the new cage and bedding level. During this time, water - but not food - was continuously available to the mice. Following acclimation, mice were briefly removed from the new cage and placed temporarily in their home cage while 20 black marbles were placed on the top of the bedding in the new cage using a 5x4 template to ensure even distribution. Once marbles were placed, mice were gently reintroduced to the new cage for thirty minutes. The number of marbles buried (defined as having greater than or equal to 75% of their surface area covered with bedding) was counted at 5min, 10min, and 30min into the test. Photographs and videos were acquired at each time point to corroborate scoring. Following the test, mice were returned to their home cages.

##### *Light-Dark Box*

The light-dark box (Triad Plastics; Winston-Salem, NC, USA) consists of a 37” l x 12” w x 6” h acrylic glass chamber divided into a 28” l x 12” w light compartment with a white floor and walls and a transparent lid and a 9” l x 12” w dark compartment with a black floor, walls, and removable lid. Movement between compartments is possible through a 4” passageway. The box was in a dim room with a high-intensity light source directed at the light compartment. At the beginning of the ten-minute session, each mouse was placed into the dark compartment facing one of the side walls. Behavior in the light/dark box was analyzed using an observer blind to the experimental condition. The number of entries and explorations into the light and dark compartments was recorded.

##### *Startle Tests*

In order, the three startle tests were Airpuff, Acoustic, and Footshock. All testing was conducted using the SR Lab Startle Response system (San Diego Instruments, San Diego, USA). Mice were placed in a ventilated chamber containing a stabilimeter, which consisted of a Plexiglas-mounted tube on a Plexiglas base. All tests were carried out with the startle box lights turned on (230 lux). Each run started with 3 minutes of habituation, followed by the startle stimuli described below. Each startle was transduced by an accelerometer located under the Plexiglas base and recorded as 1000-ms readings, beginning at the onset of each startle stimulus and lasting 1 second. Max peak startle amplitude was evaluated using the San Diego Instruments Wave Form Analysis software.

<u>Airpuff Startle:</u> An air puff startle session consists of 3 minutes of habituation followed by three runs of a single airpuff startle at one intensity (30 psi), accounting for three total startles per mouse. A full testing session of airpuff startle for each mouse lasted about 5 minutes.

<u>Acoustic Startle:</u> An acoustic startle session consists of 3 minutes of habituation followed by three runs of 3 separate acoustic startles at different intensities, totaling nine startles per mouse. Each stimulus intensity was presented three times in a randomized order, with inter-stimulus intervals ranging from 20 to 40 seconds. The three acoustic intensities were 90 dB, 95 dB, and 105 dB. Stimuli were presented in that order of intensity for all three runs. Each of the three runs was separated by an intertrial interval of 3 minutes. A full testing session of acoustic startle for each mouse lasted about 15 minutes. One mouse was excluded from analysis due to only receiving two 90dB acoustic tones.

<u>Footshock Startle:</u> A foot shock startle session consists of 3 minutes of habituation followed by nine presentations of 0.4 mA footshocks. Each footshock was separated by randomized intervals of 30s - 45s. A complete testing session of foot shock startle for each mouse lasted about seven minutes.

##### *Whole-cell patch-clamp Electrophysiology*

All cell recordings were conducted in mice previously injected with retrograde virus into the BNST to identify mid-insula-BNST cells. Mice were anesthetized via isoflurane anesthesia and sucrose was injected via pericardial perfusion with preoxygenated (95% O2/5% CO2) sucrose-based slice buffer consisting of the following (in mM): 194 Sucrose, 20 NaCl, 2 CaCl*2HCl, 4.4 KCl, 1 MgSO4, 1.2 NaH2PO4, 10 glucose, 26 NaHCO3, adjusted to pH 7.3– 7.4 and 300–310 mOsm. The 300 μm coronal slices containing the mid-insula were prepared from whole brain tissue using a Vibratome (Leica VT1200S; Leica Biosystems). Slices were then placed into a warm bath (32°C) containing the oxygenated artificial cerebrospinal fluid (aCSF; 124 mM NaCl, 2.5 mM KCl, 2.5 mM CaCl2-2H2O, 5 mM HEPES, 2 mM MgSO4, 1.2 mM NaH2PO4, 12.5 mM glucose, 24 mM NaHCO3, and 0.4 mM L-Ascorbic acid; 298–302 mOsm). Whole cell-patch clamp was performed with a pipette containing a K+-based internal solution (125 mM K-gluconate, 4 mM NaCl, 10 mM HEPES, 4 mM MgATP, 0.3 mM NaGTP, 10 mM Tris-phosphocreatine; 285–292mOsm).

##### *Channelrhodopsin-Assisted Circuit Mapping (CRACM)*

To isolate the inputs of stress-activated insular cells onto insula-BNST cells, we used channelrhodopsin-assisted circuit mapping (CRACM) (*4*) in FosTRAP mice. First, retrograde tdTomato (AAVrg.CAG.tdTomato) was microinjected into the bilateral dBNST, and channelrhodopsin-2 (AAV.hSyn.hChr2.H134R.EYFP) was microinjected into both mid-insula. Following 3 weeks of recovery, mice were injected with 4-OHT to initiate cell trapping and subjected to 1 hour of restraint stress, which initiated the expression of ChR2 in stress-activated insula neurons. Mice were then given a 4-week window for tdTomato expression in insular stress-activated cells.

Whole cell patch clamp was performed and analyzed with pClamp 11.1 (Molecular Devices). Recordings were collected using a 10 kHz sampling rate and a 2 kHz low-pass filter. Slices were transferred to an interface recording chamber and continuously perfused with 35°C aCSF at 2 ml/min. BNST projecting mid-insula cells were visualized using a mercury lamp light source and Texas Red filter cube used to illuminate tdTomato fluorophores. Mid-insula-BNST cells were patched with 4–6 MΩ recording pipettes (P-97 Micropipette Puller).

A 10ms, 470 nm blue light pulse was used to stimulate the ChR2 channels in voltage-clamp mode, holding the cell at -70mV. If a response was evoked (oEPSC), light intensity was adjusted to produce an oEPSC at 80% of the maximum response (increasing light did not increase oEPSC amplitude, and increasing light produced an action potential). The $GABA_AR$ antagonist picrotoxin (100 μM) was bath-applied after a stable baseline was established. oEPSC peak amplitude following the optical stimulus was analyzed in MultiClamp, and differences prior to and after drug wash were reported as $\log_{10}$ change to account for baseline differences in oEPSC amplitude. In a subset of stable responsive cells, after 10 mins of picrotoxin, the GluA antagonist CNQX (10 μM) and the GluN antagonist DL-AP5 (50 μM) were added to the perfusion solution. Optically-evoked recordings continued for 10 minutes or until the signal was completely abolished. Any cell with a change in access resistance that deviated 20% of the baseline resistance was excluded from analysis.

##### *Whole-Brain Light Sheet Fluorescent Microscopy*

As previously described (*5*, *6*),whole brain tissue was first collected by anesthetizing the mice with isoflurane and transcardially perfused with ice-cold phosphate-buffered saline (PBS), followed by 4% paraformaldehyde (PFA). Fixed tissue underwent SHIELD (Stabilization under Harsh conditions via Intramolecular Epoxide Linkages to prevent Degradation) using the LifeCanvas SHIELD protocol. Next, brains underwent the active SmartBatch+ (LifeCanvas Technologies) dilapidation protocol using the “Clearing” mode (limit = 35V, current limit = 1250mA, buffer temperature = 42C). This method allows for stochastic electrotransport to remove phospholipids from the brains. Next, for whole brain c-fos labeling, samples in the network reorganization experiment underwent the Immunolabeling with SmartBatch+ protocol where brains were labeled with the recommended primary, Anti-c-Fos (Abcam; ab214672; diluted to 0.6ug/mL) antibody and secondary, Donkey Anti-Rabbit IgG 640R (Biotium; 20178; 1.5:1 molar ratio). Cleared and labeled brains were index matched using EasyIndex and imaged using a lightsheet microscope (SmartSPIM).

All images were acquired at 4 µm increments using all or two of the three excitation wavelengths: 488 (Autofluorescence and EGFP), 561 (tdTomato), and 642 (c-Fos) to visualize the cells. Following acquisition, images were destriped and stitched together to generate composite TIFF images for visualization. The acquired images were then overlaid and registered to the Allen Mouse Brain Atlas. The distribution, quantity, and density of virally transduced, TRAPed, and/or immunolabeled c-fos cells were quantified using SmartAnalytics (LifeCanvas Technologies). Terminal expression in the synaptophysin experiment was observed manually/visually. Any samples with poor fluorescent expression were excluded from further analysis.

##### *Network Analysis*

Two salience network models were generated, one representing regional FosTRAP coexpression from mice during acute stress and another representing regional c-Fos coexpression from the same mice following repeated stress. Regions associated with the mouse salience network (insula, ACC, ACB, BLA, BNST, and CEA (*7*, *8*) were included as nodes. Regional boundaries were defined according to the Allen Mouse Brain Atlas. For each condition, a correlation matrix was generated by calculating the Pearson correlation of regional FosTRAP (acute) or c-Fos (repeated) expression between each pair of regions. Positive Pearson’s $r$ values were retained and used as weighted edges for network analyses. Functions from the Brain Connectivity Toolbox (*9*) were used for all network analyses. This included the calculation of global efficiency (*10*) at both the network and nodal levels. Due to global efficiency metric not being independent in our study design, statistical comparisons were not made for nodal or network level global efficiency.

### REFERENCES



**1.** B. M. Williams, J. R. Little, S. W. Centanni, Association of stress-sensitive mid-insula activity with alcohol drinking and negative affect-like behavior during abstinence in mice. *Neuropharmacology* 289, 110859 (2026).

2. S. W. Centanni, B. D. Morris, J. R. Luchsinger, G. Bedse, T. L. Fetterly, S. Patel, D. G. Winder, Endocannabinoid control of the insular-bed nucleus of the stria terminalis circuit regulates negative affective behavior associated with alcohol abstinence. *Neuropsychopharmacology* 44, 526–537 (2019).

3. D. R. Britton, K. T. Britton, A sensitive open field measure of anxiolytic drug activity. *Pharmacol. Biochem. Behav.* 15, 577–582 (1981).

4. L. Petreanu, D. Huber, A. Sobczyk, K. Svoboda, Channelrhodopsin-2–assisted circuit mapping of long-range callosal projections. *Nat. Neurosci.* 10, 663–668 (2007).

5. T. L. Adkins, A. L. Salazar, J. R. Little, E. C. Howard, S. W. Centanni, The S1–insula Circuit Differentially Modulates Alcohol Drinking and Aversive Behavior in Mice. *The Journal of Neuroscience* 46, e1588252026 (2026).

6. J. R. Luchsinger, T. L. Fetterly, K. M. Williford, G. J. Salimando, M. A. Doyle, J. Maldonado, R. B. Simerly, D. G. Winder, S. W. Centanni, Delineation of an insula-BNST circuit engaged by struggling behavior that regulates avoidance in mice. *Nat. Commun.* 12, 3561 (2021).

7. F. Mandino, R. M. Vrooman, H. E. Foo, L. Y. Yeow, T. A. W. Bolton, P. Salvan, C. L. Teoh, C. Y. Lee, A. Beauchamp, S. Luo, R. Bi, J. Zhang, G. H. T. Lim, N. Low, J. Sallet, J. Gigg, J. P. Lerch, R. B. Mars, M. Olivo, Y. Fu, J. Grandjean, A triple-network organization for the mouse brain. *Mol. Psychiatry* 27, 865–872 (2022).

8. F. Sforazzini, A. J. Schwarz, A. Galbusera, A. Bifone, A. Gozzi, Distributed BOLD and CBV-weighted resting-state networks in the mouse brain. *Neuroimage* 87, 403–415 (2014).

9. M. Rubinov, O. Sporns, Complex network measures of brain connectivity: Uses and interpretations. *Neuroimage* 52, 1059–1069 (2010).

10. V. Latora, M. Marchiori, Efficient Behavior of Small-World Networks. *Phys. Rev. Lett.* 87, 198701 (2001).
